# Multi-scale three-dimensional visualization and analysis of barley anatomy using X-ray computed tomography

**DOI:** 10.64898/2026.11.25.769201

**Authors:** J Riley Snyder, Agnieszka Gladala-Kostarz, Rebecca L. Richardson, Katy E. Statham, J Peter Etchells, Lisa-Marie Shillito

## Abstract

Methods of determining plant anatomy often rely on time-consuming preparation techniques and targeted sampling of tissues of assumed importance. This typically involves single plane 2D examination over small profiles of sub-sampled plant tissue with limited ability for 3D extrapolation of internal anatomies of plant organs. This limitation can create phenotyping bottlenecks. These bottlenecks are particularly acute in plant species that are larger than commonly used model systems, which have typically been selected for their small size and suitability for high-density growth. Many major crop species, by contrast, are larger and have more complex internal structures. In this paper, we investigated whether X-ray computed tomography (XCT) provides an effective means of overcoming this phenotyping bottleneck, using the barley stem as a model system. Sample preparation approaches and scan parameters were compared. The resulting datasets were evaluated for qualitative observation and quantitative analyses of targeted volumetric structures. We demonstrate that plant samples suitable for XCT can be prepared without extended preparation times or toxic contrast agents. Freeze-drying provided cellular-resolution imaging of mature, structurally robust tissues, whereas critical point drying provided more reliable preservation of soft tissues undergoing active development. We then show how high-resolution scan data can be used to measure anatomical features in three dimensions, generate radial attenuation profiles, and extract computationally segmented models of isolated anatomical features. The scanning and analysis methods described here provide a means of recovering plant anatomy across multiple spatial scales in 3D digital reconstructions, providing routes to quantitative phenotyping in comparisons between different accessions, growth regimes, and mutants.

**SUMMARY STATEMENT:** The three-dimensional organisation of plant tissues is fundamental to their function, yet plant anatomy is still predominantly studied using two-dimensional sections. Here, we show that laboratory X-ray computed tomography can recover barley anatomy at organ and cellular scales without using contrast agents, provided sample preparation is matched to tissue maturity. We further demonstrate quantitative cell-file measurement, volumetric attenuation profiling and machine-learning segmentation, providing a route toward three-dimensional anatomical phenotyping.

## INTRODUCTION

The study of plant anatomy is constrained by a reliance on sectioning and/or confocal microscopy. While these methods provide high-resolution cellular detail, that detail extends to only two dimensions or a limited number of cell layers. Furthermore, artefacts or morphological distortion can be introduced via time-consuming sectioning, staining and mounting. For example, 2D anatomical methods have been described as underestimating key structural parameters in leaf cellular architecture by up to 50%, underscoring the need for 3D imaging (Mathers *et al*., 2018). Thus, these limitations risk obscuring the true three-dimensional organisation of tissues. Whether in routing of the vasculature, or the positioning of the embryo within the seed, connectivity and geometry are essential to biological function. Progress in areas central to food security and sustainable agriculture, including stress physiology, crop improvement and plant health and productivity, thus stands to be improved by new methods that resolve plant development in three dimensions, to relieve a phenotyping bottleneck.

Imaging approaches that preserve spatial continuity across intact tissues and enable repeated virtual sectioning without physical disruption of the sample provide significant advantages. For small samples, typically drawn from model species like *Arabidopsis* or *Marchantia*, or thin tissues such as tomato root tips, confocal and light-sheet microscopy can achieve useful imaging depth (Hériché *et al*., 2022); however, both techniques depend on effective light penetration through the specimen. This requirement limits their applicability to large, dense tissues, where strong light absorption and scattering restrict imaging depth. As a result, despite their high cellular resolution, confocal and light-sheet microscopy are generally unsuitable for imaging intact tissues and organs in many crop species (Ovečka *et al*., 2022; Kim, 2024). Alternative examples of 3D visualisation methods include plant Dynamic Contrast-Enhanced Magnetic Resonance Imaging (pDCE-MRI), which adapts medical DCE-MRI to track paramagnetic contrast agents inside living plants. The strength of this method is non-invasive visualisation of vascular transport (Mayer *et al*., 2022), but it lacks spatial resolution for cell and tissue-type studies and has technical constraints around signal-to-noise and modelling complexity. Another example is high-resolution episcopic microscopy, a microscope-microtome-based imaging method where sequential aligned thin-section images of resin-embedded tissue are stacked to enable visualization, with a limitation being block size and throughput (Cinnamon *et al*., 2019). Finally, X-ray computed tomography (XCT) is a technique that works by taking many X-ray projections of a sample from different angles and reconstructing them computationally into a high-resolution 3D volume, allowing internal structures to be visualized. Unlike the methods described above, XCT offers the potential to visualise intact internal structures non-destructively across entire organs and tissues, making it a particularly promising approach for overcoming current phenotyping bottlenecks in crop species.

XCT is well established in engineering and materials science, and is becoming established as a method for the assessment of plant anatomy. Examples include two-dimensional projections which have been used to show vein patterning in maize mutants carrying mutations in BEL-like homeodomain transcription factors (Tsuda *et al*., 2017), and imaging of three-dimensional crown root organisation which was shown to be controlled by AP2 family transcription factors in rice, in part, using XCT projections (Mushahary *et al*., 2026). A further recent example is the employment of XCT in analysis of barley spike morphology (Ling *et al*., 2023). Nevertheless, the application of XCT to plant tissues has been limited due to their low density which results in weak X-ray attenuation and poor contrast between tissues (Staedler *et al*., 2013). These limitations are exemplified in cereal crops, where complex vascular organisation, dense tissue architecture, and large organ size also complicate high-resolution imaging of intact structures. XCT Imaging relies on variations in the Linear Attenuation Coefficient (LAC, µ) of materials to differentiate internal structures. LAC describes the fraction of a beam of radiation (X-ray or Gamma rays) absorbed or scattered per unit thickness of material (µ). In plant tissues, however, intrinsic contrast is often limited because hydrated cellular components exhibit highly similar attenuation properties. For example, although phloem sap differs in composition from surrounding tissue as it contains elevated concentrations of solutes such as sucrose, these differences produce insufficient attenuation contrast to reliably distinguish these cells from the surrounding parenchyma at cellular resolution as the LAC of phloem sap (>3.75 cm⁻¹ at 30 kV*) overlaps substantially with that of soft plant tissue (4.0 to 5.5 cm⁻¹ at 30 kV).

The effects of sample preparation on image quality and anatomical preservation have been an active area of research. In studies of resurrection plants, preparation methods influenced both achievable resolution and the appearance of internal structures (Korte and Porembski, 2011). Application of contrast agents such as osmium tetroxide, which selectively enhance differences in X-ray attenuation between tissues can increase differences in LAC. Recent advances in developing XCT for plant imaging have achieved multiscale imaging from whole organs to cellular detail in intact specimens by taking this approach (Duncan *et al*., 2022; Piovesan *et al*., 2021). Nevertheless, the heterogeneous penetration of contrast agents and their interactions with different tissues can introduce variability, potentially affecting the accuracy and reproducibility of downstream quantitative analyses. In addition, contrast enhancement substantially increases sample preparation times, with dense plant tissues requiring months for complete agent penetration (Duncan *et al*., 2022). Moreover, contrast agents are not environmentally sustainable due to their toxicity (e.g. iodine-based or heavy metal salts). New methods are thus required to enable increased sample throughput and thus assessment of a greater number of samples, and to support efforts to improve lab sustainability (Schell and Bruns, 2024). Increasing the number of samples analysed would improve the statistical power of morphological characterisation. However, as sample scanning throughput increases, the bottleneck is likely to move to the next step; image segmentation and analysis. Integration of machine learning-based segmentation into analysis pipelines could help overcome these limitations, enabling high-throughput quantitative analysis and extending XCT beyond structural imaging towards functional and physiological investigations.

Here we developed a contrast-agent-free XCT workflow capable of resolving the node tissue in barley stems at the cellular scale and thus has direct relevance for crop developmental biology applications, with broader applicability across plant systems. We systematically evaluated the effects of fixation, drying, mounting, and embedding protocols on X-ray attenuation and image quality, identifying preparation strategies that maximise cellular-level contrast and resolution without the use of contrast agents. A central objective was to generate volumetric datasets of sufficient contrast and structural fidelity to support downstream segmentation and quantitative analysis of anatomical features, that are conventionally measured by sectioning. We describe methods for tissue processing, image capture and image analysis, including image segmentation that can be used to identify phenotypes in applications that could include comparisons of anatomy between different genotypes and characterisation of changes to plant anatomy under different growth regimes.

## RESULTS

### 1. Whole-plant XCT captures organ-scale morphology

To define a baseline for method development, Golden Promise barley was grown to the flag leaf stage of development. These plants were subjected to rapid whole-mount scanning which has the advantage of preserving their native structure. However, progressive dehydration during extended scan times resulted in tissue shrinkage and loss of fine anatomical detail. Furthermore, due to the size and water content of the scanned material, achievable resolution was low, thus, internal stem anatomy was not clearly resolved, even at the tissue level. Nevertheless, internal and external stem diameters could be measured, at 50, 100, and 150 mm above the soil surface using Dragonfly (Comet) software (Makovetsky *et al*., 2018). Thus, scanning fresh samples captured gross variations in anatomy between individuals, such as number of tillers, and differences in stem diameter along the culm (**Figure 1**) and as such were valuable for rapid phenotyping, and comparative analyses of organ-scale morphology.

**Figure 1.**
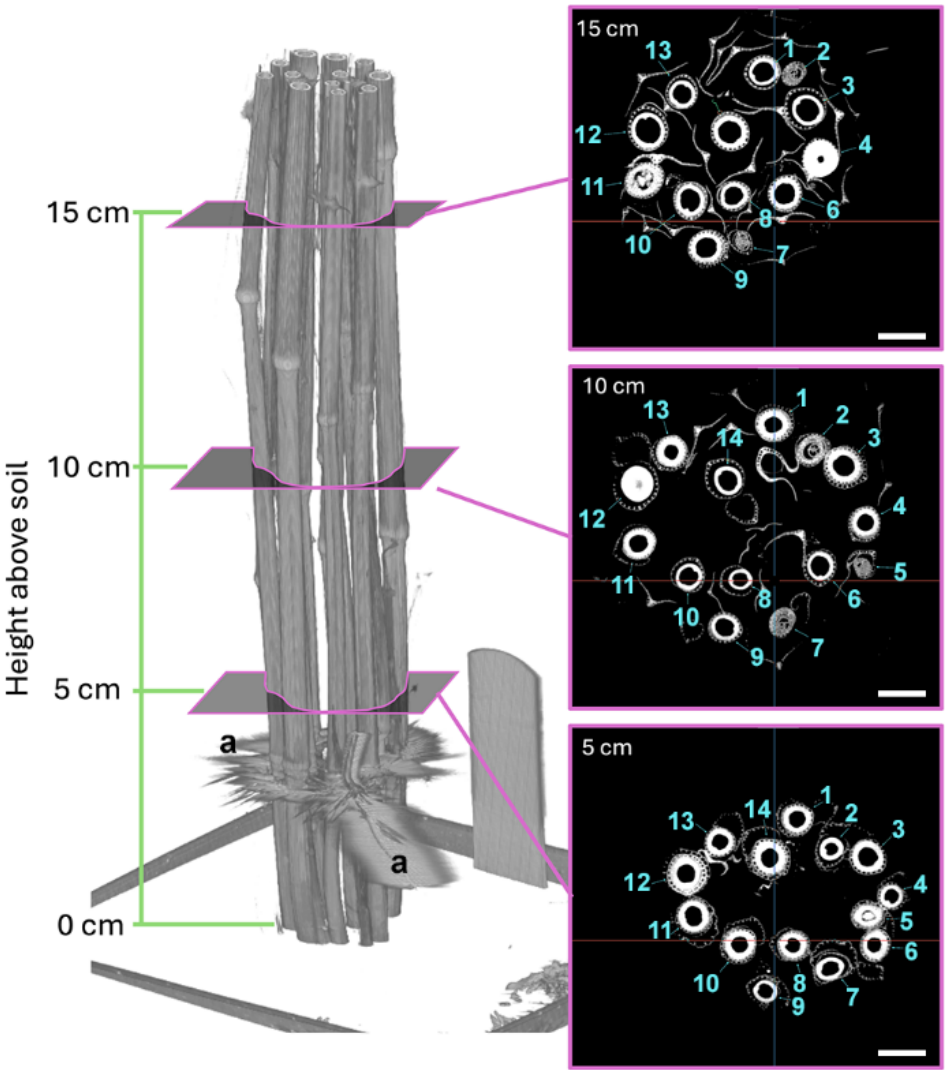
Whole-plant XR-CT captures organ-scale morphology. Example scan of fresh barley (cv. Golden Promise) at flag leaf stage. Although sample size and water content limit resolution of anatomy, and dehydration during extended scans caused tissue shrinkage and registration issues during reconstruction, applications include assessment of gross morphology. Inset images show transverse projections at 5, 10 and 15 cm above the soil surface enable determination of tiller number and internal and external culm diameters. Scales are 0.5 cm; (a) artefact due to the high attenuation of a wire twist tie.

### 2. Sample preparation determines cellular-scale anatomical preservation

XCT has a broad range of potential applications in the assessment of plant anatomy, but optimal imaging outcomes depend strongly on sample preparation. Factors such as tissue scale, region of interest and experimental throughput requirements all influence methodological choice. To evaluate these trade-offs, we compared preparation approaches including fresh tissue, glutaraldehyde-fixed wet tissue, embedded tissue, and dehydrated tissue that had been either freeze-dried or prepared in a critical point dryer. The aim here was to stabilise samples, enabling increases in scan time.

Chemical fixation of 20 mm of barley stem two nodes below the head using glutaraldehyde produced only limited gains in image contrast, as hydrated plant tissues and the surrounding void spaces exhibited insufficient differences in X-ray attenuation to allow reliable visualisation of internal structures (**Figure 2A**). In addition, fixed, hydrated samples were prone to movement during scanning, leading to movement artefacts and reduced image quality. To address this, samples were embedded in wax or resin to improve structural stability. However, while embedding effectively eliminated movement artefacts, it did not substantially improve the intrinsic contrast between tissue compartments (**Figure 2B**). This approach may still be useful for preserving gross anatomical structure in comparative studies where mechanical stability during long scans is required, but cellular-resolution analysis is not the primary objective.

**Figure 2.**
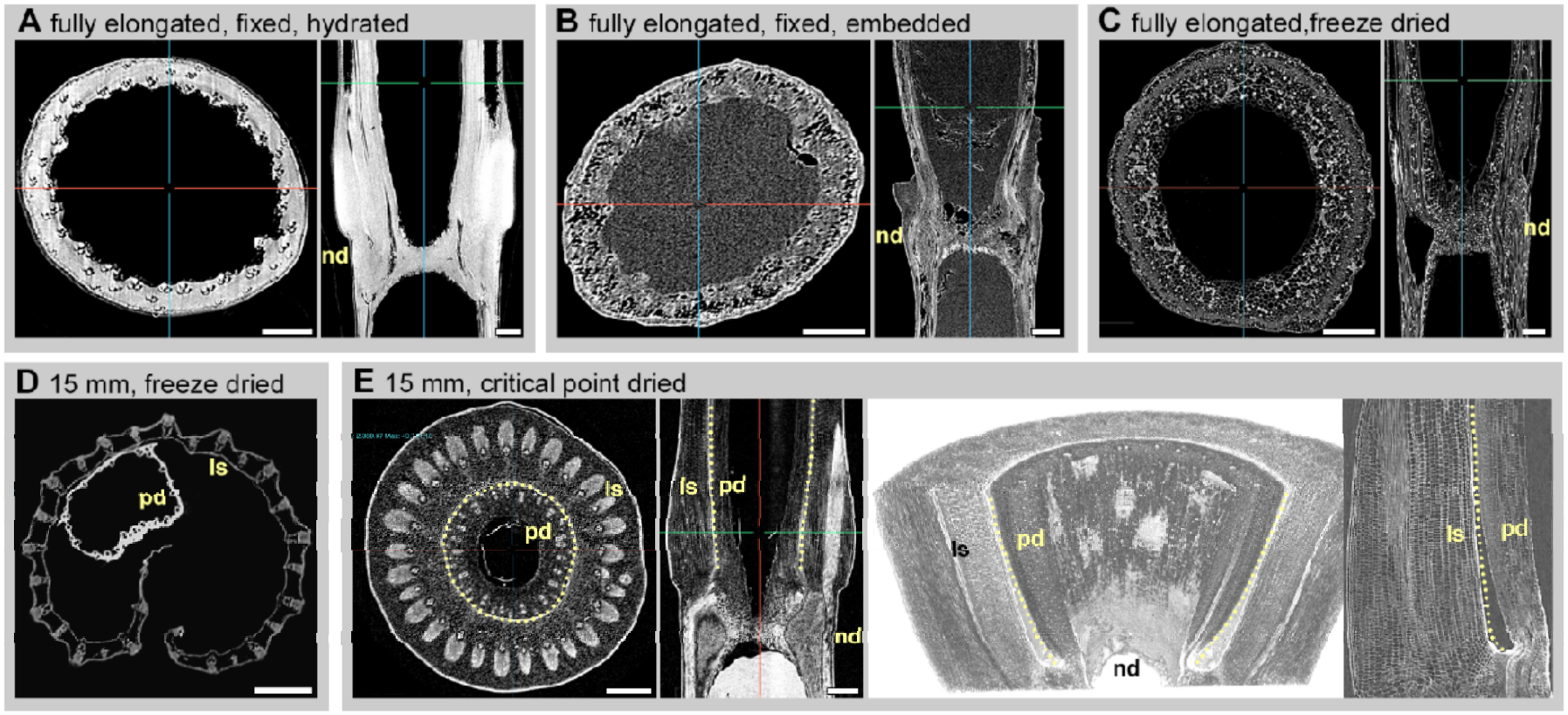
Comparison of barley stem tissue with differing preparation methods. **(A)** XR-CT scan of a fresh-cut fully elongated basal barley node with paraffin wax coating for stabilisation. The coating reduced tissue movement in the XR-CT chamber but high liquid content of tissue provided little differentiation of anatomical features. **(B)** Fully elongated basal node tissue fixed in glutaraldehyde, embedded in paraffin, and scanned using XR-CT. Some limited feature identification improvements were obtained relative to (A) but x-ray diffraction from paraffin created artefacts. **(C)** XR-CT-scanned freeze-dried basal node with larger cells visible and anatomical structures such as vascular bundles clearly defined. **(D)** Elongating 15 mm peduncle prepared and visualised under identical conditions to those in **(C)** showing loss of tissue integrity. (E) Critical point dried 15mm peduncle, visualised at cellular resolution, with preservation of anatomy. Scales are 0.5 mm; nd marks the node, ls is leaf sheath, pd peduncle; dotted lines mark the boundary between peduncle and leaf sheath.

We reasoned that sufficient contrast could be achieved in dried samples, as the difference in X-ray attenuation between dense cell walls and adjacent air-filled voids may enable cellular structures to be resolved. We first turned to freeze-drying, which was highly effective for structurally robust tissues. Freeze-dried fully elongated peduncles (i.e. the uppermost internode immediately below the spike) together with the subtending node, when collected during grain filling, produced high-quality cellular-resolution images (**Figure 2C**). Such high preservation of anatomical structures may be due to a high degree of cell wall reinforcement in this tissue at that developmental stage ensuring mechanical strength and rigidity. However, performance was strongly tissue-dependent. We found freeze-drying with standard methods to be inappropriate for analysis of soft tissues. Barley peduncles grow to approximately 150 mm in length, thus, peduncles of 15 mm in length represent excellent examples of soft tissue as they must undergo an approximately 10-fold increase in length via cell division and cell elongation (Patil *et al*., 2019). 15 mm peduncles, characterised by ongoing cell division in active growth demonstrated significant structural collapse in the freeze-dryer (**Figure 2D**). Despite these limitations, freeze-drying offered clear advantages in terms of throughput and imaging stability. Multiple samples could be processed simultaneously, and the resulting dry specimens remained immobile, enabling long-duration scans without significant deformation. This makes freeze-drying particularly suitable for medium- to high-throughput studies focused on mature or lignified tissues, where cellular architecture is sufficiently rigid to withstand dehydration.

### 3. Preparation requirements vary with tissue maturity

While freeze-drying enabled cellular-resolution imaging in mature tissues and demonstrated the potential of XCT as a powerful phenotyping tool, we sought an alternative drying method capable of preserving the cellular structure of softer, actively developing tissues. Critical point drying is widely used in tissue preparation for scanning electron microscopy and as such is known to maintain tissue structure in a broad range of samples. In XCT, longitudinal projections of a fern root were successfully accompanied by osmium tetroxide staining as a contrast agent when subjected to critical point drying (Leroux *et al*., 2009). Here, 15 mm barley peduncles, a much larger and more complex tissue, were critical point dried in the absence of contrast agents. Nevertheless, with minor modifications, the critical point drying method proved highly effective for visualization producing stable samples that could be scanned over extended periods. This resulted in consistent cellular-resolution datasets with minimal structural distortion (**Figure 2E**).

The main limitation of this approach was the constraint on maximum sample dimensions due to the dryer chamber size. The major modification to the critical point drying protocol typically used for small samples in preparation for scanning electron microscopy, was a reduction in the speed at which pressure within the chamber was returned to atmospheric pressure. The relatively large size of the samples being dried here, relative to those used in typical electron microscopy applications, resulted in tissue damage due to the speed of pressure change. We found that a 6-fold increase (to one and a half hours) was effective in returning the samples to atmospheric pressure without tears in the tissue. While these constraints increased preparation time, by bundling 10 samples of 15 mm in length and 3 mm in diameter per run, we could nevertheless obtain large sample numbers in a matter of days. Despite the drawbacks to sample dimensions, critical point drying provided the most reliable preservation of the cellular morphology, making it particularly suitable for high-resolution anatomical studies where structural fidelity is the primary requirement.

Our results show that sample preparation had a major influence on XCT image quality, affecting the preservation of tissue structure, the development of contrast, and the likelihood of sample movement (and thus resolution) during scanning. No single preparation method performed best in all situations. Instead, different approaches were better suited to different objectives, ranging from rapid assessment of gross morphology to detailed reconstruction of cellular anatomy (**Table 1**).

**Table 1.** Comparison of tissue preparation methods.

| **Prep method** | **Rationale** | **Observations** |
|---|---|---|
| Fresh tissue | Establish baseline imaging performance | Samples exhibited severe progressive dehydration-induced movement during prolonged high-resolution scans, resulting in shrinkage and blurred anatomy in resulting datasets. Residual moisture in samples resulted in limited attenuation contrast in soft tissue. |
| Fresh tissue coated in paraffin wax | Evaluate dehydration mitigation | Wax coating reduced desiccation but high-water content in the tissue limited X-ray contrast, leading to poor differentiation of internal anatomical features. |
| Glutaraldehyde-fixed, paraffin-embedded | Evaluate conventional fixation and embedding | Improved resolution relative to baseline. Paraffin generated minor diffraction artefacts in and around cells. |
| Air dry | Evaluate dried material | Suggested drying could ameliorate attenuation contrast issues. |
| Freeze-dried tissue | Evaluate desiccation method | Produced cellular-resolution datasets with excellent delineation of anatomies such as vascular bundles. Softer tissues were prone to deformation during drying. |
| Critical point dried | Test desiccation method used in electron microscopy | Produced cellular-resolution images with high preservation of delicate structures. Minimised tissue distortion in soft organs. Provided structural integrity across developmental stages. |

### 4. Acquisition parameters balance scan efficiency and anatomical definition

During the sample preparation tests, a range of scan acquisition parameters were evaluated to identify settings that provided an effective balance between scan time, image quality, and analytical throughput for both freeze-dried and critical point-dried barley tissues. The primary goal was to maximise the clarity of the structure to achieve an image resolution that would enable sample characterisation and quantification to the smallest possible scale, while minimising the production of artefacts from the scan process that were associated with long acquisition times.

The optimal scan parameters were observed at 40 kV and 200 µA, which provided the best balance between scan quality and acquisition efficiency. At these settings, two strategies were found to be particularly effective depending on the intended application. First, in scans which were of sufficient quality for comparative phenotyping, a rotation step size of 0.20 degrees, without frame averaging, significantly reduced scan time to less than one hour while providing sufficient image quality to identify detailed morphological traits. Fully elongated freeze-dried barley peduncles scanned under these parameters produced images of sufficient quality to allow measurement of cell and tissue dimensions. Second, a step size was decreased to 0.08 degrees and frame averaging was increased, keeping the energy level at 40 kV. This provided a superior signal-to-noise ratio and clearer tissue boundaries without sacrificing the attenuation differences between tissue types through higher energy scans. The cell edges were sharper relative to each other and to voids (**Figures 2C**, **3**), albeit with increased acquisition time of up to 5 hours.

**Figure 3.**
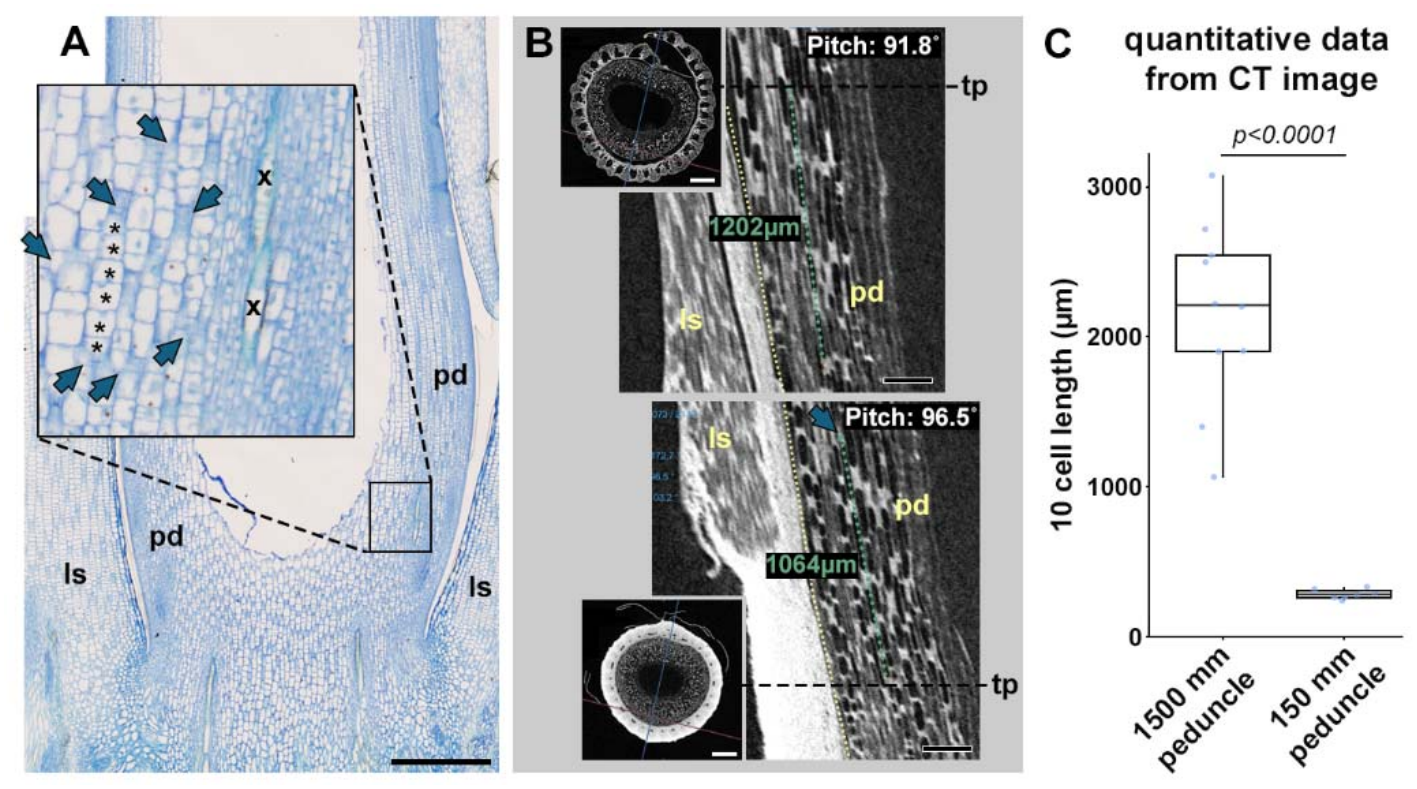
XR-CT enables measurement of cell-file length in curved structures. **(A)** longitudinal section through a 15 mm peduncle base and node. Highlighted region illustrates the issue with extracting quantitative data from sections. Asterisks mark a cell file. Blue arrows point to places where cell files enter/leave the plane of section. Cells files differ in characteristics dependent on proximity to xylem vessels. **(B)** XR-CT projections from a 150 mm peduncle. A single cell file is marked along a 10-cell length with a green dotted line, split between upper and lower images and observable in its entirety with a 4.7° pitch rotation. Inset images show transverse projections at the position marked by the black dotted line on the longitudinal projection. The lower transverse projection is positioned 0.75 mm above the junction of the leaf sheath and peduncle. **(C)** Boxplot showing quantification of equivalent cell files from peduncles of 150 and 1500 mm in length. x denotes xylem cells, pd marks peduncle, ls marks leaf sheath. Blue arrows point to cell files leaving the section/projection. In (B) yellow dotted line marks the leaf sheath/peduncle boundary. In (C) significant differences were determined using a student’s t-test. Scales are 0.5 mm in (A) and in longitudinal projections in (B). In transverse projections (B) scales are 0.2 mm.

Low-energy scans (∼30 kV, 60 µA) in combination with small rotation step sizes (0.08– 0.10 degrees) did not improve resolution. While these scans produced clear differentiation between plant tissue enabling the identification of adjoining anatomical structures, especially in softer tissue, the resultant longer acquisition time resulted in sample movement during the scan likely due to the hygroscopic nature of the dried tissue, the movement being due to absorption of water vapour. This led to reduced differentiation of anatomies in denser tissues. These effects were particularly apparent in high-resolution scans below 8 µm per voxel and step sizes at or below 0.10 degrees. While partially overcome by acclimatising specimens in the base of the scanner’s sample chamber at normal running temperatures, results were nevertheless too inconsistent to be a reliable solution. Overall, Scans at 40 kV and 200 µA consistently produced scans around 3 µm per voxel at a rate that matched or significantly reduced the time of the ∼30 kV, 60 µA scans without sacrificing critical resolution of individual cells within barley nodes.

### 5. Three-dimensional reconstruction enables measurement of cell-file length

Cell length is a key determinant of plant morphology. A combined length of a file of 10 adjacent cells measured along their longitudinal axis (10-cell length) can be used as a measure of cell elongation in comparisons of phenotypes (Taylor *et al*., 2001; Beemster and Masle, 1996; Botwright *et al*., 2005; Gilissen *et al*., 1996). However, measurement of inner tissues in sections relies on cell files being aligned parallel to the plane of section. Furthermore, proximity to tissue boundaries can have implications on cell length. For tissues with curved architectures, obtaining accurate 10-cell length measurements becomes impossible because individual cell files cannot be followed consistently within a single section. One major advantage of XCT is that parameters such as 10-cell length can be measured directly in three dimensions, allowing cell files to be followed through curved and complex tissues.

To test this, we again turned to barley peduncles which are narrower at the base in a cell division zone and curve outwards before straightening in a zone of cell elongation (**Figure 2E**). As such, we were not able to determine 10-cell lengths in anatomical sections in these tissues (**Figure 3A**). By contrast, 10-cell length could be accurately determined in XCT data by altering the axes of projection (**Figure 3B**). To demonstrate this principle, we compared 10-cell lengths at 0.75 mm above the point at which the adaxial leaf surface met the stem in peduncles that were 15 mm in length compared to those 150 mm in length. Cells were longer in peduncles of increased length in parenchyma cells at a position devoid of other cell types and mid-way between vascular bundles, as determined by observation of transverse projections (**Figure 3C**). These results demonstrate that using the tissue preparation and scanning parameters described above quantitative data at cellular resolution could be obtained, at least for the samples described here.

### 6. Volumetric attenuation profiles quantify radial tissue organisation

During scanning of peduncles using XCT, we encountered an unexpected contrast between plants grown in different locations within the greenhouse. While the plants in different locations had similar light, temperature, and water regimes, the air currents varied between 0 and 2.2 ms^-1^, depending on position relative to the cooling system. The resulting XCT datasets revealed clear differences in tissue density, likely associated with cell wall deposition, reflecting differences in thigmorphogenesis. These responses were immediately visible in the reconstructed volumes. However, their magnitude and distribution cannot be reproducibly quantified using conventional light microscopy, which cannot adequately capture deep internal tissues at the required volumetric scale.

A previous method used grey-value profiling to measure wood formation in seasonal tissues (Lehnebach *et al*., 2021). Here we reasoned that a similar analytical approach that generates Radial Attenuation Profiles (RAPs), whereby these anatomical observations can be extracted as three-dimensional quantitative descriptors of radial tissue organisation, may provide an enhanced tissue characterisation. RAPs produced data from three-dimensional volumes, which contained multiple full cells and tissue types. This volumetric approach preserved the anatomical context while reducing errors arising from small anatomical differences between samples. As such, this approach provided quantitative descriptors of radial tissue organisation. RAPs were used to characterise thigmorphogenesis in barley peduncles, the rationale being that they might offer a means of analysing tissues in plants subjected to differing air flows as differences in thick-walled epidermis and ground tissue, vascular tissue, and thin-walled ground tissue may be observed.

A standardised volumetric region of interest (vROI) aimed to represent all the tissue types found along the radial axis of the peduncle. Thus, within the XCT reconstruction for each sample (**Figure 4A**), vROIs extended from the epidermis to the inner boundary of the peduncle parenchyma, encompassing the scattered radially distributed vascular bundles. The geometry of the vROIs was standardised, where the longitudinal and tangential axes were the same across samples while the radial dimension varied according to any difference in peduncle thickness. This approach ensured that equivalent anatomical regions were represented while preserving the complete radial extent of the stem. Each vROI was subdivided into ten equal intervals from the epidermis. Each of these intervals represented 10% of the total radial distance, providing a comparative framework independent of variation in stem diameter (**Figure 4B-D**). Following the setting of vROIs, the images were analysed for differences in attenuation (where attenuation is the fraction of a beam of X-ray radiation lost as it passes through each voxel of the vROI). The attenuation differences were divided into eight bins with the first being represented by voids in the tissue, characterised by low attenuation and the last represented by the densest tissue. The volumetric makeup of each attenuation class was calculated within each interval within the vROI, producing a spatial profile of attenuation across the thickness of the peduncle (**Figure 4C-E**). Indeed, samples grown under conditions of higher air movement demonstrated increases in the number of voxels per bin associated with higher attenuation profiles (**Figure 4E**). While this study used RAPs to assess changes associated with thigmorphogenesis, this approach provides a framework for extracting a variety of quantitative traits from XCT datasets in plants.

**Figure 4.**
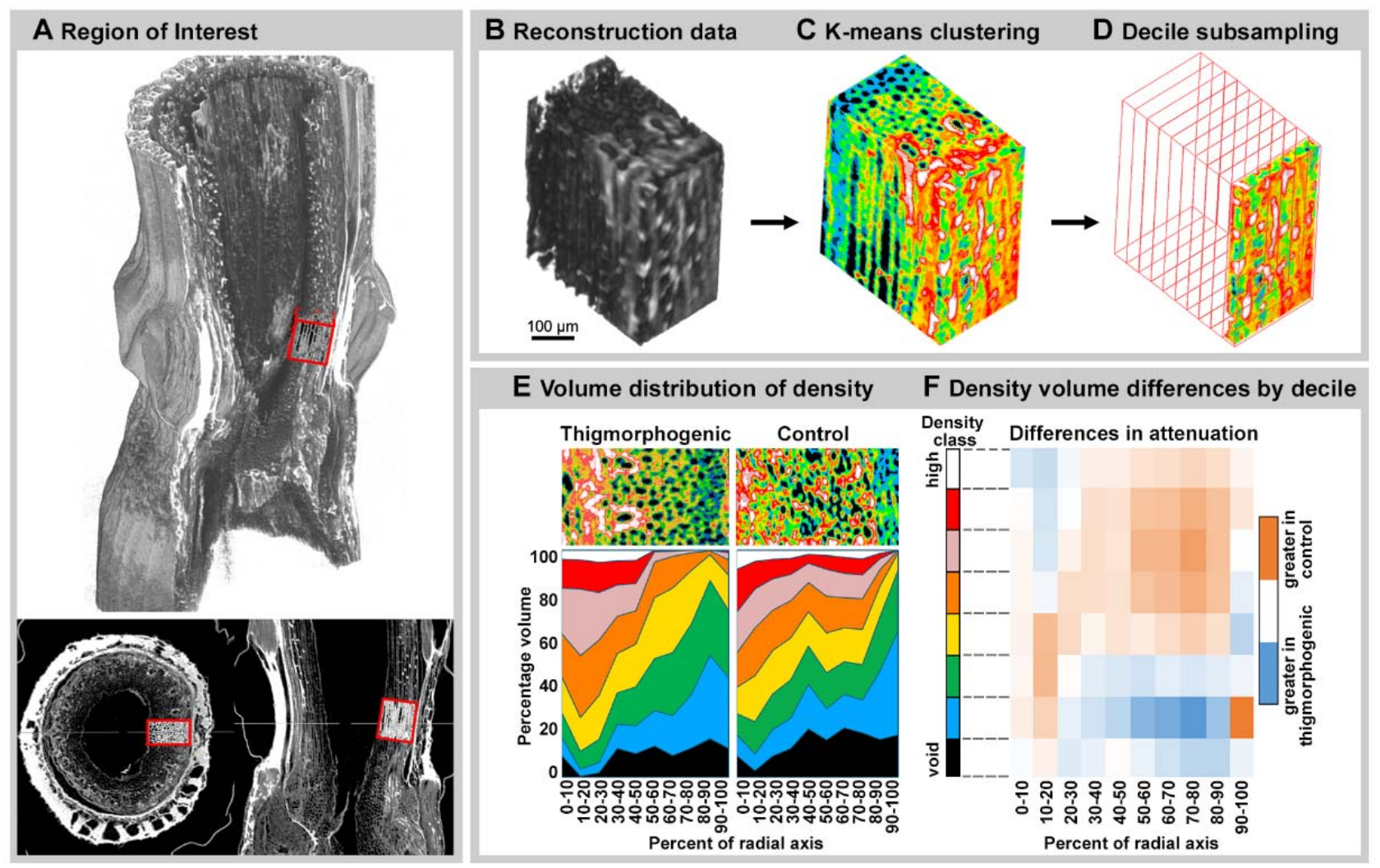
Visualisation of radial attenuation profiles in plants grown under differing mechanical stress. (**A**) Selection of a volumetric region of interest (vROI), indicated in red within the reconstructed peduncle and corresponding transverse and longitudinal sections. (**B)** Reconstructed XR-CT data within the selected vROI. (**C**) K-means clustering assigns voxels to eight attenuation classes, ranging from void space (black, lowest attenuation) to the highest-attenuation class (white). (**D**) Subdivision of the vROI into ten equal radial intervals, each representing 10% of the distance from the epidermis towards the pith cavity. (**E**) RAPs for representative plants grown under higher (left hand side; thigmorphogenic) or lower (right hand side; control) stress. Stacked areas show the percentage of each radial interval’s volume occupied by each attenuation class. (**F**) Heatmap comparing the average volume fraction of each attenuation class between in higher (n=7) or lower (n=6) mechanical stress at successive radial intervals. Blue indicates a greater fraction under high mechanical stress, orange indicates a greater fraction under standard conditions. Scale bar is 100 µm (B).

### 7. Machine-learning segmentation reveals three-dimensional vascular architecture

Trained U-Net models developed through Comet’s Dragonfly software are reported to enable fast three-dimensional segmentation of features of interest (Makovetsky *et al*., 2018). Here we tested whether the preparation methods described above would allow reconstruction of vascular tissues from freeze-dried barley stem nodes (**Figure 5A**). Reconstructions not only illustrated the complex organisation of nodal vasculature along the apical-basal axis, revealing how individual vascular bundles split and diverge through the node into the stem and leaf sheath above. Reconstruction data also revealed vascular cells arranged along the radial axis connecting the vascular bundles in the apical-basal orientation to the middle of the node (**Figure 5B-D**). Thus, the combined preparation method and subsequent analysis enabled segmentation of continuous anatomical structures that contribute to the mechanical support and water and nutrient transport within nodes. The development of the automated workflow thus provided new insight into the three-dimensional anatomy of nodal tissues, which has been difficult to reconstruct reliably from traditional two-dimensional analyses. This demonstrated the potential of machine-learning segmentation, accompanied by the preparation methods described above, as an exploratory tool for investigating and comparing complex internal plant anatomy. As such this method will be a powerful tool in mutant analysis, or comparison of different cultivars and accessions.

**Figure 5.**
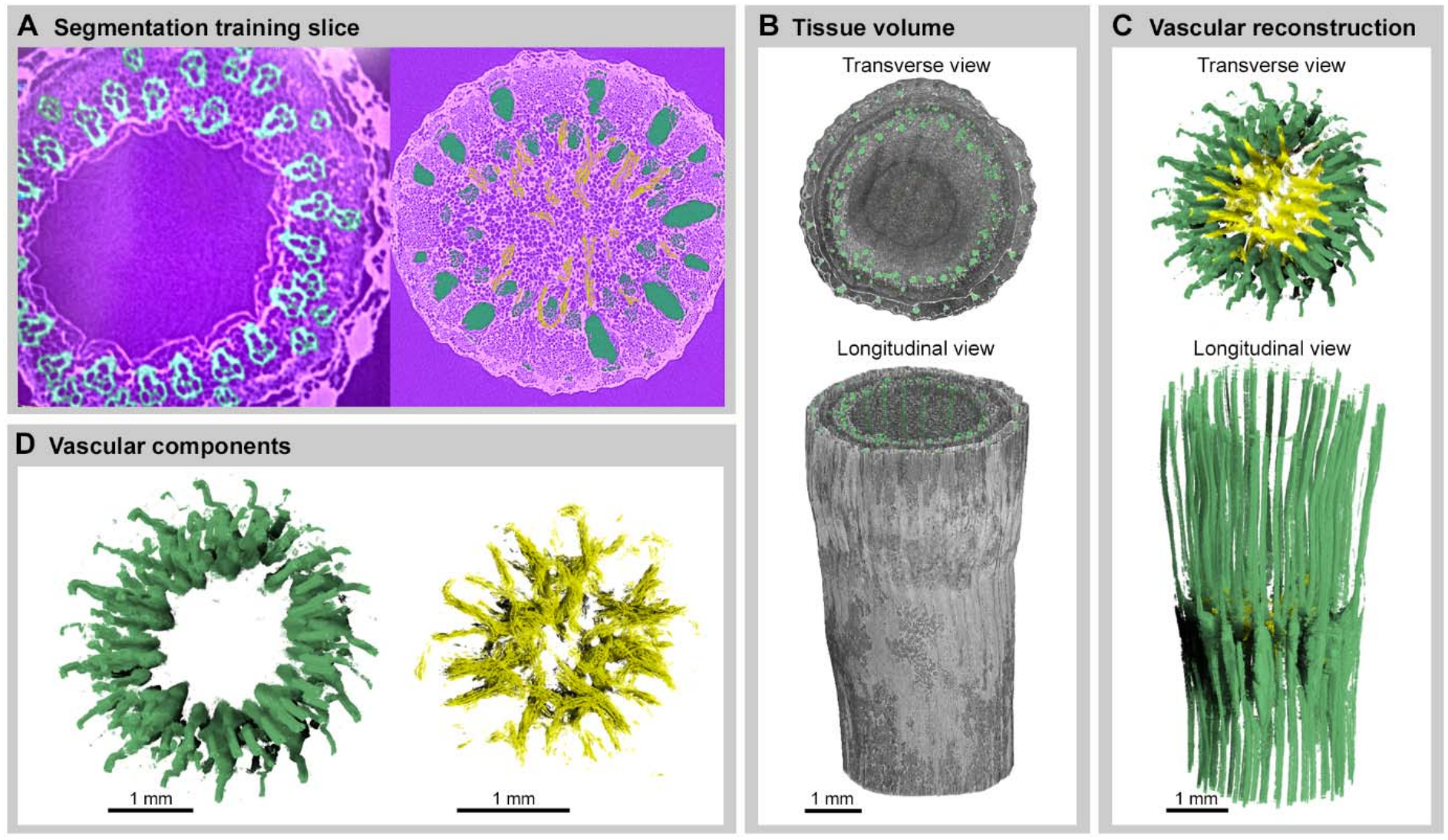
XR-CT segmentation and vascular reconstruction at the node. (**A**) example of a manually segmented training slice used to train the segmentation model. (**B**) entire tissue volume with vascular bundles segmented in green. (**C-D**) Vascular bundles shown without the remaining tissue volume. Bundles aligned to the apical-basal axis are shown in green, while those aligned on the radial axis in yellow. In (**C**) the upper image shows the top view, while a side-view is shown in the lower image. Isolated apical-basally orientated vascular bundles in green (left) or radially arranged vascular cells in yellow (right) are shown in (D). Scales are 1 mm.

## DISCUSSION

In this paper we assessed and developed tissue preparation, imaging, and analysis methods for plant phenotyping using XCT. The results demonstrate that laboratory XCT can define plant anatomy across multiple spatial scales. However, the optimal imaging strategy depends on the biological question, tissue maturity, and required throughput (**Figure 6**). Fresh samples provide means of rapidly capturing gross morphology, whereas cellular-scale imaging requires preparation strategies that increase contrast and maintain structural stability during longer acquisitions (**Figure 1**). This is consistent with previous applications of XCT in plant biology, that demonstrated the potential of the technique for non-destructive imaging (Duncan *et al*., 2022; Piovesan *et al*., 2021). Our results extend these observations by showing that these trade-offs are not determined solely by scanner configuration but are strongly influenced by the physical and developmental properties of the tissue being imaged.

**Figure 6.**
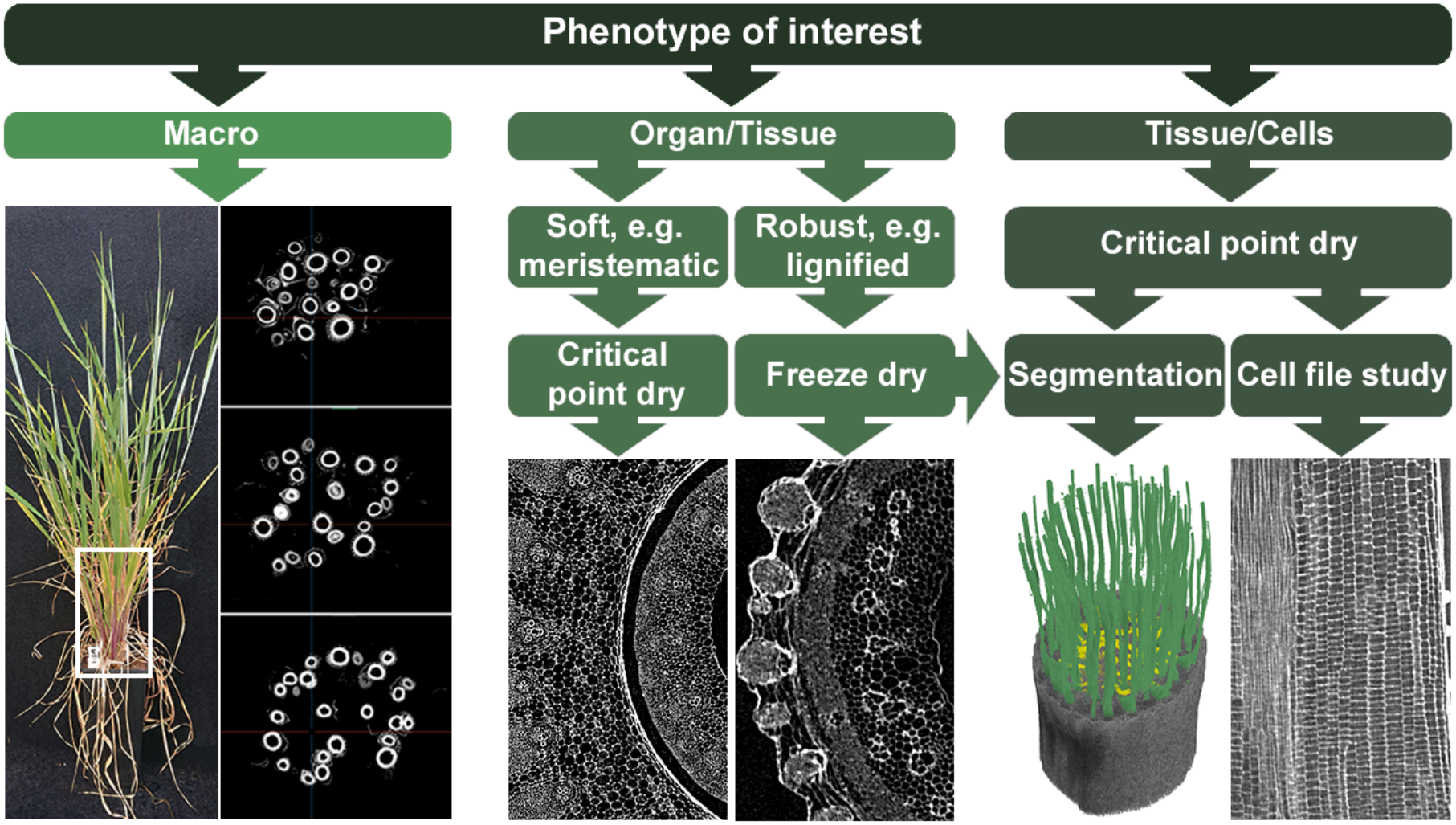
Tissue maturity guides XR-CT preparation. Flow diagram showing suggested preparation methods. Freeze-drying enables cellular-resolution imaging of mature barley peduncles, with throughput and mechanical stability advantages. Critical point drying better preserves delicate, developing tissues prone to dehydration-induced collapse or distortion, but dryer chamber size limits sample size. Preparation and XR-CT settings must balance tissue mechanical properties, preservation, required resolution and throughput, especially when quantifying cellular dimensions or tissue organisation.

### Workflows differ by tissue type and developmental stage

Our investigation of preparation methods highlighted that sample preparation was inherently linked to imaging performance, shaping both image quality and the type and amount of information that can be extracted from the resulting datasets. Freeze-drying provided cellular-resolution imaging of mature (**Figure 3**), structurally robust tissue and offered advantages in throughput and mechanical stability. In contrast, critical point drying provided more reliable preservation of delicate tissues undergoing active development (**Figure 2**). Here, however, sample size was constrained by the critical point dryer chamber size. Thus, an understanding of the required resolution and experimental throughput or statistical power required, is essential in selection of preparation method (**Figure 6**). In our experiments, we found that mature barley peduncles had undergone substantial structural reinforcement, making them resistant to the mechanical stresses associated with water removal. In contrast, rapidly elongating peduncles contain tissues that are still undergoing cell division and cell elongation and were therefore more susceptible to collapse or distortion during dehydration (**Figure 2**). This distinction would be particularly important when the biological question concerns cellular dimensions or tissue organisation, because preparation-induced deformation may obscure or alter the anatomical features being quantified. Thus, we found that tissue maturity needed to be considered alongside XCT settings during the experimental design phase, with preparation protocols adapted to the mechanical properties of the tissue rather than applied uniformly across developmental stages (**Figure 6**).

### Three-dimensional imaging enables quantitative anatomical analysis

A major advantage of XCT is that anatomical features can be determined in tissue represented in three dimensions. We used 10-cell-length measurements to illustrate the limitations imposed by conventional sectioning when cell files are curved or not aligned with the plane of section (**Figure 3A**). In such cases, measurements from two-dimensional sections may not accurately represent cell length along the file. By allowing the projection axis to be adjusted to the orientation of the tissue, XCT provides a more flexible approach to quantifying cellular dimensions in anatomically complex regions (**Figure 3**). Three-dimensional reconstruction also reveals spatial relationships that are difficult to trace through individual sections. The reconstruction of vascular bundles in nodes, where longitudinal and transverse vascular strands are both present, illustrated how vascular connections branch and extend into adjacent organs (**Figure 5**). Given the complexity of vascular organisation at the node, it would not be possible to characterise this morphology with 2D methods. Of further note is the mechanical strength of the nodes from fully elongated barley stems, which makes them extremely challenging to section, even with histology resins. Thus, XCT represents one of the few (or only) methods by which such phenotypes could be gathered.

Beyond the visualisation of plant anatomy, our experiments demonstrated that defining RAPs in tissue segments provides a framework for quantitative analysis of tissue structure. Unlike conventional line-profile approaches, which sample attenuation along a single path and may be sensitive to local anatomical variation, RAPs quantify attenuation across volumetric regions containing multiple cells and tissues. Here, higher-resolution scans which focussed on the stem indicated the potential of XCT RAP data for characterising differences in treatments. Using Dragonfly, false-colour rendering of Hounsfield Units (HU), which represent X-ray attenuation, was applied to identify differences in HU ranges associated with different treatments. These HU intervals could be subsequently isolated through segmentation to provide a quantitative assessment of phenotypic differences between different barley growth conditions. In our test case, spatial information was retained while variation across the radial organisation of the peduncle, attributed to differences in thigmorphogenesis, was defined (**Figure 4**). Although attenuation values do not directly identify specific tissue types or cell-wall compositions, as attenuation changes reflect differences in the ability of X-rays to pass through a structure, the distribution of attenuation differences between treatment classes nevertheless provided a quantitative basis for comparing tissue development between samples. Such measurements can be interpreted where uniformity of imaging and sample preparation condition is ensured, as measured values may be influenced by factors other than tissue anatomy alone. Together, these approaches illustrate how XCT can extend plant anatomical analysis beyond visualisation towards quantitative phenotyping. This reflects a wider development in plant phenotyping, where the extraction, representation and quantitative analysis of three-dimensional datasets are increasingly recognised as important components of imaging workflows (Akhtar *et al*., 2024; Harandi *et al*., 2023).

### Automated phenotyping

Integrating machine-learning-based segmentation into analysis workflows could substantially increase throughput, allowing XCT datasets to be used for quantitative phenotypic analysis as well as structural characterisation. In the present study, segmentation provided valuable anatomical information such that, following training, automated segmentation of vascular tissue in barley nodes was repeatable across samples. Because a single genotype grown under uniform conditions was used here, as expected, the resulting volumetric models did not reveal phenotypic differences. Thus, this segmentation analysis should be viewed as a proof of concept. Nevertheless, the work demonstrates that complex internal structures can be extracted from reconstructed XCT datasets and represented as three-dimensional objects, creating new opportunities for quantitative measurement and comparison. Future studies using larger annotated datasets will determine how robust the approach is for automated phenotyping of different accessions.

### Closing remarks

XCT analysis of water-rich plant tissue has not typically yielded suitable scans for cellular scale analysis without the use of contrast agents. In this work, we overcame these issues with the use of drying techniques which in turn enabled development in quantitative and qualitative phenotyping. Nevertheless, limitations remain. It was not possible to resolve live tissue at high resolution, and as such the methods described here would not be applicable to valuable live samples. Furthermore, our testing was applied to a plant system considerably larger than model systems such as Arabidopsis due to the limitations of resolution of the available XCT equipment. Thus, while the value of 3D reconstruction may be similar in analysis of plants across scales, it remains a question for further research as to the limits of the procedures described here across species at the lower end of the size scale. As such contrast-agent-free approaches may not be universally applicable to all species, developmental stages, or tissues. Despite these limitations, we did develop methods for observing differences in anatomy observed under different growth conditions, and these methods could be applied to varied biotic and abiotic stresses, or among mutants and different plant varieties or cultivars. Conventional sectioning presents challenges particularly in ensuring consistent positioning of the region selected for analysis particularly complex tissue arrangements such as those found at the node. We have shown that XCT can be used to overcome these limitations.

In summary, young plant tissue containing high concentrations of water does not yield suitable scans without the use of contrast agents. Freeze-dried and critical point dried tissues were scanned to cellular-level resolution, enabling segmentation of targeted anatomical structures for volumetric examination. 3D visualisations of segmented anatomies from XCT scans provided insights into the morphology of barley nodal tissue. The combination of appropriate sample preparation, targeted attenuation analysis and segmentation modelling provided a route toward quantitative three-dimensional phenotyping using XCT.

## MATERIALS AND METHODS

### Plant material and sample selection

Plants of *Hordeum vulgare* L. (cv. Golden Promise) were used in this study. Seeds were germinated and grown under controlled conditions (16 hours light/8 hours dark; 16/13 °C day/night). Nodal tissues were collected for analysis from primary stems at two stem elongation stages in peduncles, i.e. the internode below the spike: early elongation (peduncle 15 mm long) and the fully elongated peduncle stage. The tissue consisted of the node itself and approximately 10 mm of adjacent internode tissue above the node. A further set of experiments made use of basal nodes, i.e. the lowest node on the primary stem, which was collected at the same developmental stage. Stem fragments containing the targeted node were excised using a razor blade with minimal mechanical disturbance.

### Sample preparation

Samples were either imaged fresh or prepared using fixation and dehydration-based protocols. For chemical fixation, tissues were incubated in 2.5% (v/v) glutaraldehyde for 2 hours at 4 °C, followed by dehydration through an ethanol series and paraffin embedding, using a TP1020 tissue processor, or resin-embedded in JB4 (Etchells and Turner, 2010). A subset of samples was air-dried for three weeks and stored in airtight containers with silica desiccant. Another subset of samples was freeze-dried using a lyophiliser Christ Alpha 1-4 LSC plus freeze-dryer (Martin Christ, Germany) at a target pressure of 0.1 mbar for 16 h. Another subset of samples was critical point dried using a Leica critical point dryer (Leica Microsystems, Germany) following transfer to 100% ethanol with 25 liquid CO_2_ exchange cycles as the transitional fluid. After reaching the critical point, pressure was slowly released to complete the drying process. A comparative evaluation of freeze-dried versus CPD samples was performed using fully developed basal nodes, 15mm peduncles, and fully elongated peduncles to determine optimal preparation methods for each organ type.

### Whole-plant imaging

Barley plants were scanned at the flag leaf stage. Plants were cut to 400 mm in height, including pot, to fit in the sample chamber. Internal and external stem diameters were measured at 50, 100, and 150 mm above the soil surface using Dragonfly (Comet) software (Makovetsky *et al*., 2018).

### XCT acquisition and reconstruction parameter optimisation

All XCT imaging was conducted using a Bruker SkyScan 1273 system with the exception of one sample (shown in Figure 2E), which was scanned with a Bruker X4 Poseidon. All scans were acquired over a full 360° rotation, and no filters were used for any scans. Initial low-energy scans were performed at 30 kV, with a voxel size of 3.3 µm to evaluate tissue contrast, structural preservation, and susceptibility to artefacts.

The optimal scan parameters were found to be 40 kV and 200 µA. A rotation step size of 0.20° without frame averaging was used for scans intended for comparative phenomic analyses, while a step size of 0.08° with frame averaging was used where improved signal-to-noise ratio and clearer tissue boundaries were required. Beam-hardening correction was applied during reconstruction at 20%. Ring artefact correction was applied at the acquisition stage.

### Three-dimensional cell-file measurements

To test whether 10-cell length could be captured in three dimensions, peduncles of 15 mm in length were examined. Node-adjacent basal tissue was measured from 0.75 mm above the point at which the adaxial leaf surface met the stem. 10 cell length above the node was determined from a starting point 1.5 mm above the leaf-stem junction. Whether in apical or basal projections, 10-cell length could be determined by altering the axes of projection.

### Machine-learning segmentation workflow

Target anatomical features, specifically vascular bundles and radially elongated nodal cells, were manually labelled as Regions of Interest (ROIs) within 24 training slices using Dragonfly’s (version 2022.2.0.1399) Segmentation Wizard. Using this training dataset, multiple machine-learning approaches were tested such as U-Net and Random Forest; a U-Net convolutional neural network produced the most reliable segmentation under the chosen parameters (depth level 4, 64 filters per layer, input of 3 consecutive slices).

The trained U-Net model was then applied to full-volume datasets to generate 3D reconstructions of key anatomical structures. Segmentation revealed the spatial distribution of vascular bundles as they pass through the node and diverge into the stem and leaf sheath. Radially elongated cells were found to encase these bundles, suggesting a potential supporting or guiding structural role in nodal organisation.

### Volumetric data collection and radial attenuation profiles

To quantify radial variation in tissue density within the barley peduncle, a standardized volumetric region of interest (vROI) was defined within reconstructed XCT datasets using Dragonfly (Object Research Systems, Montreal, Canada). Scans were acquired at 40 kV and 200 μA using a rotation step of 0.2°, producing reconstructed image volumes with an isotropic voxel size of 3 μm.

Each vROI consisted of a cuboid with fixed dimensions of 500 μm in height and 250 μm in width. The height of the cuboid was oriented parallel to the longitudinal axis of the stem, while the width was aligned tangentially to the stem circumference. The radial length of the cuboid was defined individually for each specimen so that it extended from the epidermis to the endodermis. Standardising the height and width ensured that equivalent tissue volumes were sampled between specimens, while allowing the radial length to vary to accommodate natural differences in stem thickness.

To reduce the continuous greyscale attenuation data into a reproducible series of discrete attenuation classes, the reconstructed image stack was processed using Dragonfly’s K-means clustering filter. K-means clustering was selected because it provides an objective, unsupervised method for classifying voxels according to their X-ray attenuation without the need for user-defined threshold values, thereby reducing operator bias and enabling direct comparison between specimens. The filter was configured using eight clusters, four iterations, a random seed of 42, and fourteen reference slices. Eight clusters were selected as an optimal compromise between simplification and preservation of biologically meaningful variation.

The lowest attenuation class represented void space within the stem, while the remaining classes described the spectrum of tissue attenuation. Increasing the number of clusters resulted in greater subdivision of attenuation values but primarily captured image noise rather than additional anatomical information. The resulting Multi-ROI dataset assigned every voxel to one of eight attenuation classes, which were visualised using an eight-colour lookup table (LUT). Although attenuation class was used for segmentation, the resulting spatial distribution of attenuation classes provides a quantitative representation of relative tissue density throughout the sampled volume.

To characterise radial variation in attenuation, each vROI was subdivided into ten equal segments along its radial axis, extending from the epidermis towards the endodermis. Each segment therefore represented 10% of the total radial distance through the peduncle, providing a standardised framework for comparing attenuation patterns independently of stem diameter. The subdivision generated ten volumetrically equivalent sampling intervals that collectively described the complete radial profile of the stem.

The Multi-ROI dataset was subsequently partitioned according to these ten sampling intervals, allowing attenuation statistics to be extracted independently for each radial segment. For every interval, the voxel count and total segmented volume occupied by each attenuation class were calculated and exported as comma-separated value (.csv) files for statistical analysis.

The exported datasets were subsequently used to construct radial attenuation profiles, in which the volumetric abundance of each attenuation class was plotted as a function of radial position from the epidermis to the endodermis. This approach preserves the spatial organisation of tissue attenuation rather than reducing the stem to a single average density measurement, thereby providing a quantitative description of radial tissue architecture that can be directly compared among plants, developmental stages, or experimental treatments.

## ACKNOWLEDGEMENTS

The authors gratefully acknowledge funding from BBSRC (Grant number BB/X000559/1 to JPE and LMS). We acknowledge the North East Material Culture Analytical Suite (NEMCAS), funded by AHRC (AH/Z506151/1; AH/V011642/1), for providing access to analytical facilities. The authors also acknowledge input on imaging from James Carr (Blue Scientific).

